# Intrinsic epidermal signaling shapes early psoriasis- and atopic dermatitis-associated inflammatory trajectories in 3D human skin organoids

**DOI:** 10.64898/2026.12.01.770283

**Authors:** P Grudzien, D Trubetskoy, LC Tsoi, BE Perez White, I Budunova

**Affiliations:** Department of Dermatology, Northwestern University, Chicago, IL; Department of Dermatology, University of Michigan, Ann Arbor, MI; Department of Dermatology, Rush Medical College, Chicago, IL; SBDRC, Department of Dermatology, Northwestern University, Chicago, IL

## Abstract

African American (AA) individuals have a higher risk of atopic dermatitis (AD), whereas White non-Hispanic (WNH) individuals are more susceptible to psoriasis, however the molecular basis for these differences remains poorly understood. We tested whether healthy AA and WNH epidermis display distinct early responses to diseaseassociated cytokines using 3D human skin organoids (HSO) generated from neonatal keratinocytes and treated for 72 h with Th1/Th17 (TNF-α + IL-17) or Th2 (IL-4 + IL-13) cytokines. RNA sequencing revealed remarkable population-specific differences. WNH HSO developed a stronger transcriptional response to Th1/Th17 cytokines, whereas AA HSO stronger responded to Th2 stimulation, based on the number and magnitude of differentially expressed genes, including psoriasis- and AD-associated markers. Cytokines also differently affected epidermal differentiation, with filaggrin and loricrin expression markedly reduced in WNH HSO but preserved/increased in AA HSO. Unexpectedly, Th2 cytokines induced robust activation of STAT6, STAT3, STAT1, and NF-κB in AA HSO, whereas WNH HSO exhibited predominantly canonical STAT6 activation. Th1/Th17 cytokines preferentially activated ERK1/2 in WNH HSO and NF-κB in AA HSO. These findings demonstrate that human skin organoids model early population-specific inflammatory trajectories and suggest that intrinsic epidermal signaling may shape early responses toward AD- or psoriasis-associated programs.

## Introduction

Psoriasis and atopic dermatitis (AD) are among the most common chronic inflammatory skin diseases that affect 5-10% of individuals worldwide, with an increasing trend every year (Bylund et al., 2020; Chen et al., 2022; Kowalska-Oledzka et al., 2019; Skayem et al., 2025). Although both disorders result from dysregulated interactions between epidermal cells and the immune system, they differ significantly in their immune polarization, molecular signatures, and skin pathology. Psoriasis is primarily driven by the IL-23/Th17 axis together with TNF-a-mediated inflammation, keratinocyte hyperproliferation, induction of antimicrobial peptides and epidermal differentiation genes (Kamata and Tada, 2023; Lowes et al., 2014). In contrast, AD is characterized predominantly by Th2 cytokines, particularly IL-4 and IL-13, which affect epidermal barrier function, lipid metabolism, alter keratinocyte differentiation, and stimulate production of keratinocyte-derived cytokines and chemokines (Czarnowicki et al., 2026; Weidinger and Novak, 2016). Both diseases comprise multiple molecular endotypes, reflecting significant heterogeneity in inflammatory pathways and clinical presentation especially in AD patients (Czarnowicki et al., 2026; Tokura and Hayano, 2022).

Marked population differences have been reported in the risk and clinical manifestations of these diseases. African American (AA) individuals have a higher prevalence of AD and often develop more severe or treatment-resistant disease than White non-Hispanic (WNH) individuals, whereas psoriasis is more common in WNH populations (Abrouk et al., 2017; Agbai et al., 2014; Alexis and Blackcloud, 2014; Eichenfield et al., 2014; Feldman et al., 2019; Halder and Nootheti, 2003; Liu et al., 2026; Mei-Yen Yong and Tay, 2017; Price et al., 2020; Yan et al., 2018). Transcriptomic studies have demonstrated that in AA patients AD lesions exhibit enhanced Th2/Th22 polarization accompanied by variable activation of Th1- and Th17-associated pathways, and a lower frequency of filaggrin lossof-function mutations than observed in patients of European ancestry (Liu et al., 2026; Nomura et al., 2020; Sanyal et al., 2019; Wongvibulsin et al., 2021).

These findings suggest that differences in disease susceptibility and progression may involve distinct inflammatory programs in WNH and AA lesional skin. Moreover, these differences may already exist in clinically normal skin. We previously reported that AA healthy skin and AA keratinocytes growing in 3D cultures display proinflammatory transcriptomic, proteomic, and inflammatory signaling profiles beginning early in life (Klopot et al., 2022; Lili et al., 2019; Trubetskoy et al., 2026). Because keratinocytes are not only structural components of the epidermis but also active regulators of skin inflammation (Jiang et al., 2020; Kamata and Tada, 2023; Klimitz et al., 2025) intrinsic differences in their responses to inflammatory cytokines may affect subsequent disease development. However, whether some types of healthy epidermis are inherently predisposed to develop psoriasis-like or AD-like inflammatory responses has not been directly investigated.

3D human skin organoids (HSO) generated from primary keratinocytes provide a physiologically relevant model for investigating early epidermal responses independent from infiltrating immune cells. It is known that exposure of HSO to Th1/Th17 or Th2 cytokines reproduces many typical morphological and molecular features of psoriasis and AD respectively, including alterations in epidermal morphology, keratinocyte differentiation, and inflammatory gene expression (Eyerich et al., 2019; Peters et al., 2026; Reddersen et al., 2026; Scheurer et al., 2024; Todorovic et al., 2022). Thus, these models provide a unique opportunity to examine whether intrinsic properties of healthy keratinocytes/epidermis determine the earliest stages of inflammatory response programming.

Here we tested hypothesis that AA and WNH keratinocytes in healthy epidermis utilize distinct cytokine response programs using AA and WNH 3D HSO treated with Th1/Th17 (TNF-a+IL-17) and Th2 (IL-4+IL-13) cytokine cocktails Via analysis of epidermal morphology, transcriptomic profiling, and cell signaling studies, we demonstrate that AA organoids preferentially activate AD-associated molecular programs in response to Th2 cytokines, whereas WNH organoids respond more robustly to Th1/Th17 stimulation. Together, these findings suggest that intrinsic differences in healthy epidermal landscape architecture may contribute to the earliest divergence of inflammatory pathways underlying susceptibility to AD and psoriasis.

## Materials and Methods

### 3D Human Skin Organoids (HSO)

HSO provided by the SBDRC STEM Core were generated using normal human epidermal keratinocytes (NHEKs) isolated from AA and WNH neonatal foreskins, as previously described (Klopot et al., 2022). We used four individual primary AA and four WNH keratinocyte cell lines/group. Grouping was based on mothers’ self-reported ethnicity. Published data indicate that self-reported African American ancestry correlates with genotyping at approximately 95% (Yaeger et al., 2008). HSO were cultured at the air–liquid interface for 10–12 days prior to treatment to promote keratinocyte differentiation and skin barrier establishment. Mature HSO with an established epidermis were treated for 3 days with Th1 (IL-17 + TNF-α, 10 ng/mL each) or Th2 (IL-4 + IL-13, 30 ng/mL each) cytokine cocktails; control HSO were treated with 0.02% BSA (vehicle control). The concentration of cytokines was selected following literature reports (Eyerich et al., 2019; Peters et al., 2026; Reddersen et al., 2026; Scheurer et al., 2024; Todorovic et al., 2022). Fresh cytokines were added twice during media changes, and 24 hrs after the last media change, the HSO epidermal compartment was isolated. Part of epidermis was fixed in formalin, embedded in paraffin for hematoxylin and eosin (H&E) staining. The rest of epidermis was snap-frozen and stored at -80C for RNA and protein extraction. In all experiments, control HSO generated from the corresponding donorderived keratinocytes served as endogenous control for analysis.

### Protein Extraction and Western blotting

HSO epidermis was homogenized by syringing. Proteins were extracted using the Urea Sample Buffer (USB), consisting of 8mL deionized Urea, 500uL 20% SDS, 1mL glycerol, 320uL 1.875M Tris (pH 6.8) and 100uL 0.1% Pyronin Y. Protein concentration was determined by Amido Black Assay on a Victor X plate reader (PerkinElmer). Proteins were resolved by SDS-PAGE and transferred to nitrocellulose membranes. The membranes were blocked by 5% non-fat milk (Bio-Rad) in Tris-Buffered Saline with Tween-20 (TBST) and incubated overnight at 4 °C with primary antibodies followed by secondary antibodies incubation for 1 hour at room temperature. Membranes were imaged using AZURE ECL reagents and the AZURE Chemidoc digital imager (AZURE Biosystems). GAPDH antibodies were used to normalize for equal sample loading. Membranes were re-probed with GAPDH Ab after incubation in Stripping Buffer (Bio-Rad) for 20 minutes, washed twice with TBST and blocked with 5% non-fat milk for 60 minutes. Data visualization and statistical analysis was conducted using GraphPad PRISM. Western Blot and Microscopy images were analyzed using FIJI (ImageJ). The differences in the protein expression between control and treated HSO were assessed by unpaired two-tailed Welch’s t-test.

We used following antibodies for Western blot analyses: p65/RelA-S536 (Cell Sig #3033), pERK1/2 Ab specific for Thr202/Tyr204 in ERK1 and Thr185/Tyr187 in ERK2 (Cell Sig #4695), p-STAT sampler Kit: p-STAT1 Tyr701, p-STAT3-Tyr705, p-STAT6-Tyr641 (Cell Sig #9914), GAPDH (Cell Sig #2118), anti-Rabbit IgG (Cell Sig #7074P2).

### RNA extraction and qRT-PCR

HSO epidermis was homogenized on ice by syringing in QIAzol (Qiagen) buffer. RNA was extracted following the miRNeasy kit (Qiagen) protocol. RNA concentrations were analyzed using RNA Qubit analysis (NUSeq Core, Northwestern University).

qRT-PCR analysis of target genes was done using a LightCycler96 Instrument (Roche Life Science). Housekeeping gene Rpl27 was used as normalization/loading control. Primers were designed using NCBI BLAST. The differences in the expression between control and treated AA and WNH samples were assessed by unpaired twotailed Welch’s t-test.

### RNA-sequencing and analysis of data

The total RNA-seq was conducted by the Northwestern University NUSeq Core Facility. The quality of RNA samples was analyzed on Agilent Bioanalyzer 2100. The Complete Genomics MGIEasy RNA with rRNA Depletion kit was used to prepare sequencing libraries from 400 ng input RNA. The Complete Genomics DNBSEQ-G400 FCL flow cell was used to sequence the libraries with the production of single-end, 100 bp reads.

### RNA-seq Analysis

The quality of reads, in FASTQ format, was evaluated using FastQC. Reads were trimmed to remove Illumina adapters from the 3’ ends using Cutadapt. Trimmed reads were aligned to the Homo sapiens genome (hg38) using STAR (Dobin et al., 2013). Read counts for each gene were calculated using htseq-count (Anders et al., 2015) in conjunction with a gene annotation file for hg38 obtained from Ensembl (http://useast.ensembl.org/index.html). Normalization and differential expression were calculated using DESeq2 that employs the Wald test (Love et al., 2014). The cutoff for determining significantly differentially expressed genes was by an FDR-adjusted p-value less than 0.05 using the Benjamini-Hochberg method and Fold change <1.5. The RNA-seq raw files were submitted to GEO repository, the accession number is GSE344511 (the data will become publicly available on January 03, 2027).

Lists of differentially expressed genes (DEGs) in lesional psoriasis and lesional atopic dermatitis compared to normal skin are from GSE121212 (Tsoi et al, 2019, PMID: 30641038).

Gene Set Enrichment Analysis (GSEA, https://www.gsea-msigdb.org) was done via comparison of DEG lists with Reactome molecular signatures (gene sets derived from online pathway databases and PubMed publications).

### GTRD analysis of transcription factors putative binding sites in DEG promoters

For the analysis of putative NF-kB, AP1and STAT target genes among DEGs, we employed GTRDs webtool (http://gtrd.biouml.org/). GTRD database combines the results of ∼ 23,000 ChIP-Seq experiments performed in 30 cell types, and reports site count information for 65,000 transcribed DNA regions with ENSEMBL IDs. We selected meta-clusters and maximum gene distance of 5000 bp for target genes. For the human transcription factors NF-kB (RELA/P65), AP1 (c-JUN and c-FOS), STAT1 and STAT3 putative binding we used strict distance parameters (100, 1000 bases from promoter) to increase rigor. Unfortunately, the GTRD database has limited STAT6 information. All transcription factor targets were sorted by number of binding sites and only >1 site count targets were selected. The generated list was cross checked with DEGs from RNA sequencing to determine overlap. The GTRD clusters are not tissue-specific and do not contain ChIP-Seq information from skin cell types.

### Statistical analysis

Western Blot and Microscopy images were analyzed using FIJI (ImageJ). Statistical analyses of the data were performed by non-parametric unpaired two-tailed/sided Welch’s t-test using GraphPad Prism 10 software (GraphPad). A P value <0.05 was considered statistically significant.

## Results

### Morphological changes in AA and WNH HSO induced by Th1/Th17 and Th2 cytokines

To assess early morphological responses to inflammatory cytokines, organoids generated from AA and WNH neonatal keratinocytes (four independent HSO cultures per group) were treated for 72 h with Th1/Th17 (TNF-α + IL-17) or Th2 (IL-4 + IL-13) cytokine cocktails. Consistent with previous reports (Eyerich et al., 2019; Peters et al., 2026; Reddersen et al., 2026; Todorovic et al., 2022), both cytokine cocktails reproduced characteristic diseaseassociated epidermal phenotypes in HSO. Th1/Th17-treated organoids developed some features typical of epidermis in psoriasis skin, including hypogranulosis and parakeratosis (**Fig. 1B**). In contrast, Th2-treated HSO exhibited changes characteristic of atopic dermatitis, including orthokeratosis, spongiosis, hypogranulosis, and disorganization of the basal epidermal layer (**Fig. 1C**). We did not observe significant morphological differences between AA and WNH organoids at this early time point.

**Figure 1.**
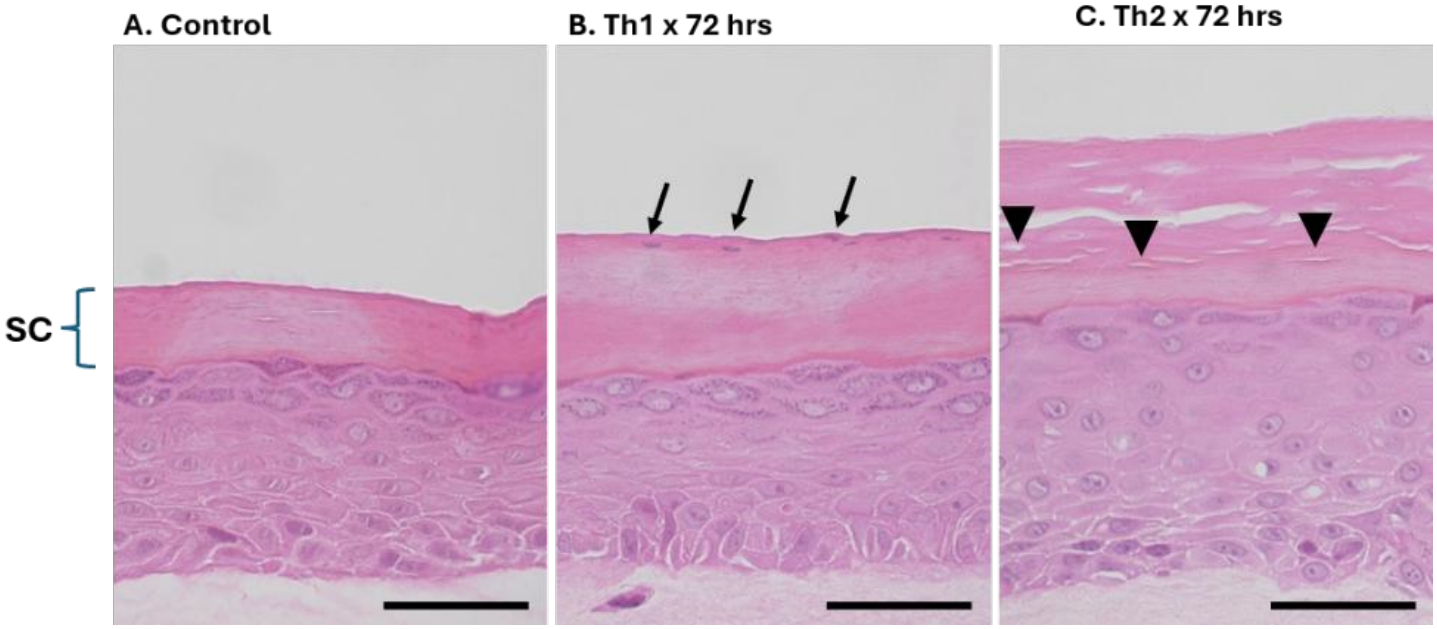
Effect of Th1 and Th2 cytokine cocktails on HSO morphology. Mature AA and WNH HSO (4/group) were treated with vehicle control (0.2% BSA), Th1 cytokines (TNFa+IL17, 10 ng/ml each) or Th2 cytokines (IL4+IL13, 30 ng/m each) for 72 h. Hematoxylin and eosin (H&E) staining was done in formalin-fixed, paraffin-embedded samples of HSO epidermis. **A.** Control; **B.** Th1 x 72 hrs; **C.** Th1 x 72 hrs. **Note**: Treatment with Th1 cytokines (B) resulted in increased stratum corneum (SC), a change of keratohyalin granule deposition and parakeratosis (keratinocytes with nuclei in the stratum corneum, arrows). Treatment with Th2 cytokines (C) induced thickening of stratum corneum with orthokeratosis (keratinocytes without nuclei in keratin layer, arrowheads), hypogranulation, spongiosis and disorganized basal layer. Scale bar is 50 m.

### Differential transcriptomic responses of AA and WNH HSO to Th1/Th17 and Th2 cytokines

RNA-seq analysis revealed striking differences in response to cytokines in AA and WNH organoids. While AA HSO mounted a markedly stronger transcriptional response to Th2 cytokines, WNH HSO responded preferentially to Th1/Th17 stimulation (**Fig. 2**). These differences were revealed both in the number of differentially expressed genes (DEGs, FC>1.5; FDR <0.05) and in the magnitude of gene expression changes. Following Th2 stimulation, AA HSO exhibited 1,065 DEGs compared with only 293 DEGs in WNH organoids. Conversely, Th1/Th17 cytokines altered expression of 182 genes in WNH HSO but only 87 genes in AA HSO. Box-plot analysis further demonstrated significantly larger expression changes among both upregulated and downregulated genes in AA organoids following Th2 treatment and in WNH organoids after Th1 treatment (**Fig. 2B**), confirming a significantly greater sensitivity of AA epidermis to Th2 cytokines and WNH epidermis to Th1 cytokines.

**Figure 2.**
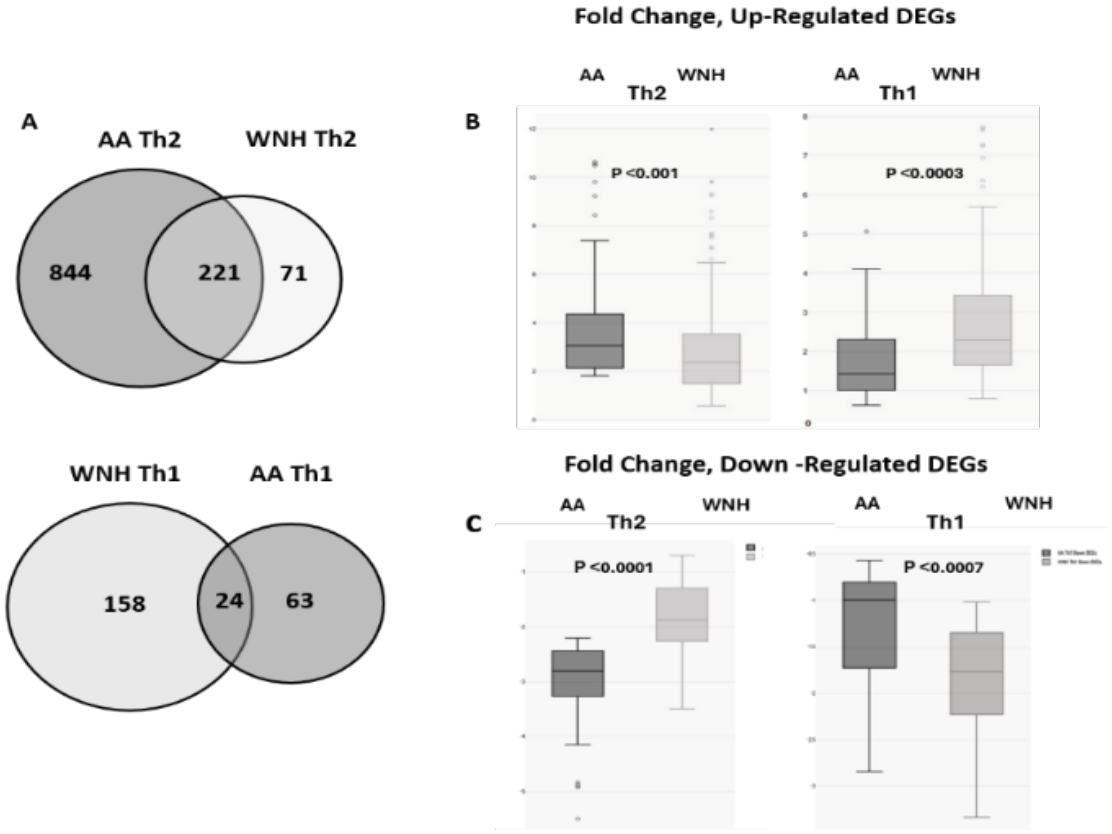
Differential transcriptomic response of AA and WNH HSO to Th1/Th2 cytokines. AA and WNH HSO (4 per group) were treated with Th1 and Th2 cytokine cocktails or vehicle control for 72 h (as in Fig. 1). RNA was isolated from epidermal compartment and subjected to RNA-seq analysis. **A.** Increased transcriptomic signatures (DEGs, FC>1.5; FDR<0.05) in AA HSO after Th2 treatment and in WNH HSO after Th1 treatment; **B.** Box plot analysis of upregulated DEG fold change. **C.** Box plot analysis of down-regulated DEG fold change.

Despite a large difference in DEG numbers, the Th2 transcriptional response was largely conserved between the two populations as approximately 76% of DEGs identified in WNH HSO were also differentially expressed in AA organoids (Fig. **2**). However, AA keratinocytes additionally regulated more than 800 unique genes, demonstrating substantial amplification of this shared transcriptional program.

Gene Set Enrichment Analysis (GSEA, https://www.gsea-msigdb.org) further highlighted these differences. In AA HSO, Th2-regulated genes were enriched predominantly by cytokines and interleukins signaling including IL4/IL-13, innate immune responses, extracellular matrix organization, receptor tyrosine kinase signaling, lipid metabolism (**Fig. 3**). WNH organoids shared several inflammatory and lipid metabolism pathways but with substantially fewer genes and lacked enrichment of extracellular matrix-associated pathways. Instead, WNHspecific responses were enriched primarily for small molecule transmembrane transport and metabolic processes.

**Figure 3.**
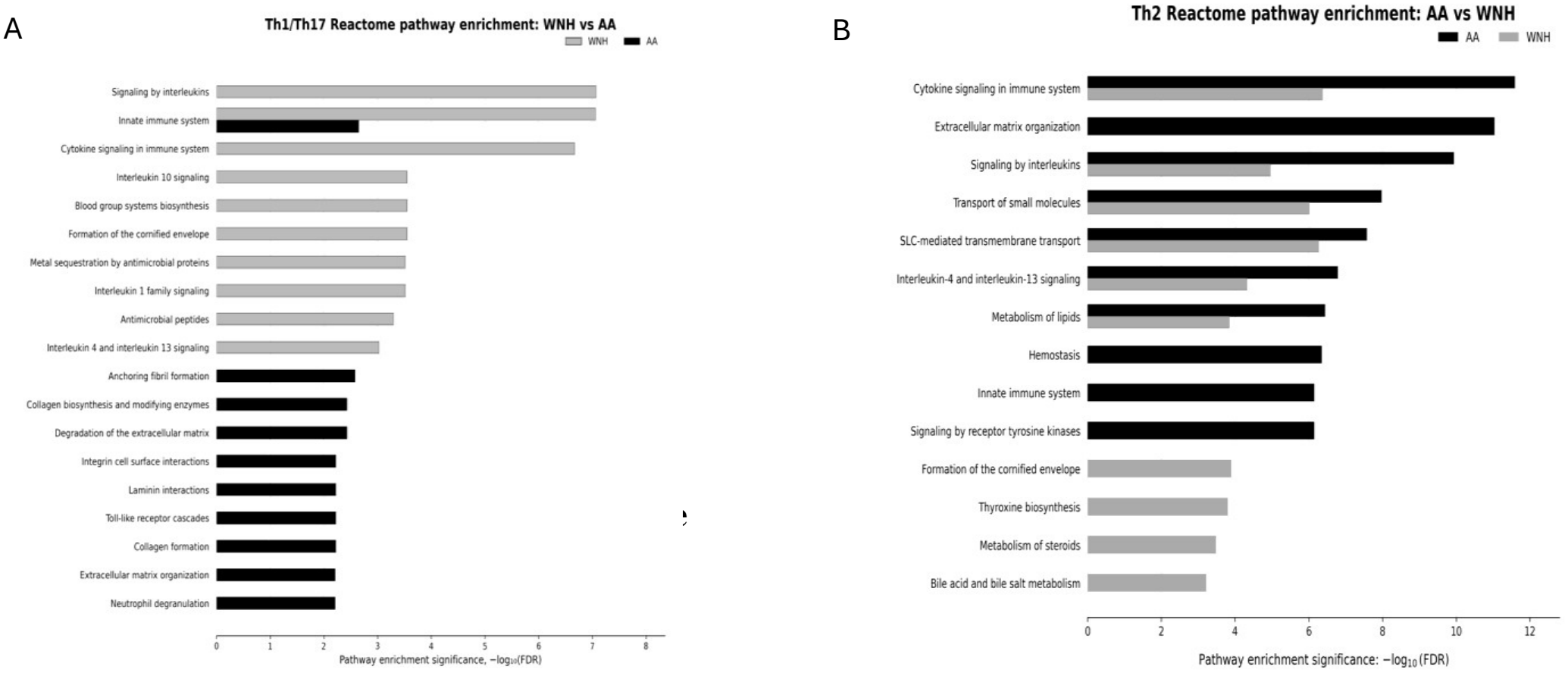
GSEA pathway enrichment analysis of DEGs induced by Th1 and Th2 cytokines in AA and WNH HSO. AA and WNH HSO (4 per group) were treated with Th1 and Th2 cytokine cocktails or vehicle control for 72 h (as in Fig. 1). RNA was isolated from epidermal compartment and subjected to RNA-seq analysis (as in Fig. 2). GSEA pathway enrichment analysis of all DEGs* (FC>1.5; FDR <0.05) with Reactome molecular signatures (GSEA, https://www.gsea-msigdb.org). *As the number of DEGs in AA HSO after Th2 treatment exceeded 500 genes allowed, we used a stricter criterion for fold change -FC>1.75.

Analysis of individual DEGs supported this interpretation. Th2 cytokine cocktail preferentially induced in AA HSO numerous cytokines and cytokine receptors (IL1A, IL20, IL36G, IL13RA1/2, IL10RA/B, IL6R), chemokines (CXCL6, CXCL8, CCL2, CCL20), and multiple members of the TNF/TNF receptor superfamily. In addition, analysis revealed an induction of multiple positive regulators of STAT, NF-kB, and MAPK signaling in AA organoids, including JAK2, MAPK1/ERK2, MAP3K14 (NF-κB inducing kinase, NIK), TNFSF11 (RANKL), TNFSF15, TNFSF18, TNFSF19, MAPKBP1. This suggests that AA keratinocytes recruit multiple signaling modules capable of amplifying downstream inflammatory responses. WNH organoids induced only a limited subset of these signaling regulators (NIK, IL10RA, TNFSF18 and TNFSF19).

In contrast, WNH organoids preferentially activated a psoriasis-associated transcriptional program following Th1/Th17 stimulation (**Fig. 3**). Moreover, Th1/Th17 cytokines induced markedly different transcriptional programs in AA and WNH organoids as only 27% of protein-coding DEGs were shared between the two HSO types. Further, GSEA analysis demonstrated that WNH HSO preferentially activated inflammatory pathways highly relevant to psoriasis: IL-1 family signaling, innate immunity, antimicrobial peptide production, and cornified envelope formation (**Fig. 3**). These pathway changes were accompanied by robust induction of inflammatory mediators, including CCL20, CXCL1, CXCL3, IL1B, IL20, IL36G, IRAK1, and IRAK3, together with TNF superfamily genes. WNH organoids also displayed marked upregulation of several members of the SPRR family involved in epidermal differentiation and barrier remodeling.

In comparison, AA organoids exhibited a much more restricted response to Th1/Th17 cytokines. Although GSEA identified modest enrichment of innate immune signaling and neutrophil degranulation, the predominant pathways involved extracellular matrix organization and tissue remodeling (**Fig. 3**). Consistent with these findings, AA HSO selectively induced only a limited number of inflammatory genes, including IL36G, MAPKAPK3, TNFSF15, S100A9, and S100A12, while downregulating extracellular matrix genes such as COL4A5 and COL7A1. q-RT-PCR confirmed the RNA-seq findings (**Fig. 4**). Psoriasis-associated genes, including S100A7 (psoriasin), PI3 (elafin), and DEFB4B (Scheurer et al., 2024; Todorovic et al., 2022; Tsoi et al., 2019), were preferentially induced in WNH organoids following Th1/Th17 stimulation, whereas AD-associated genes, including CA2, CH25H, and TSLP (Peters et al., 2026; Reddersen et al., 2026), were more strongly induced in AA HSO following Th2 treatment. (**Fig. 4A**)

**Figure 4.**
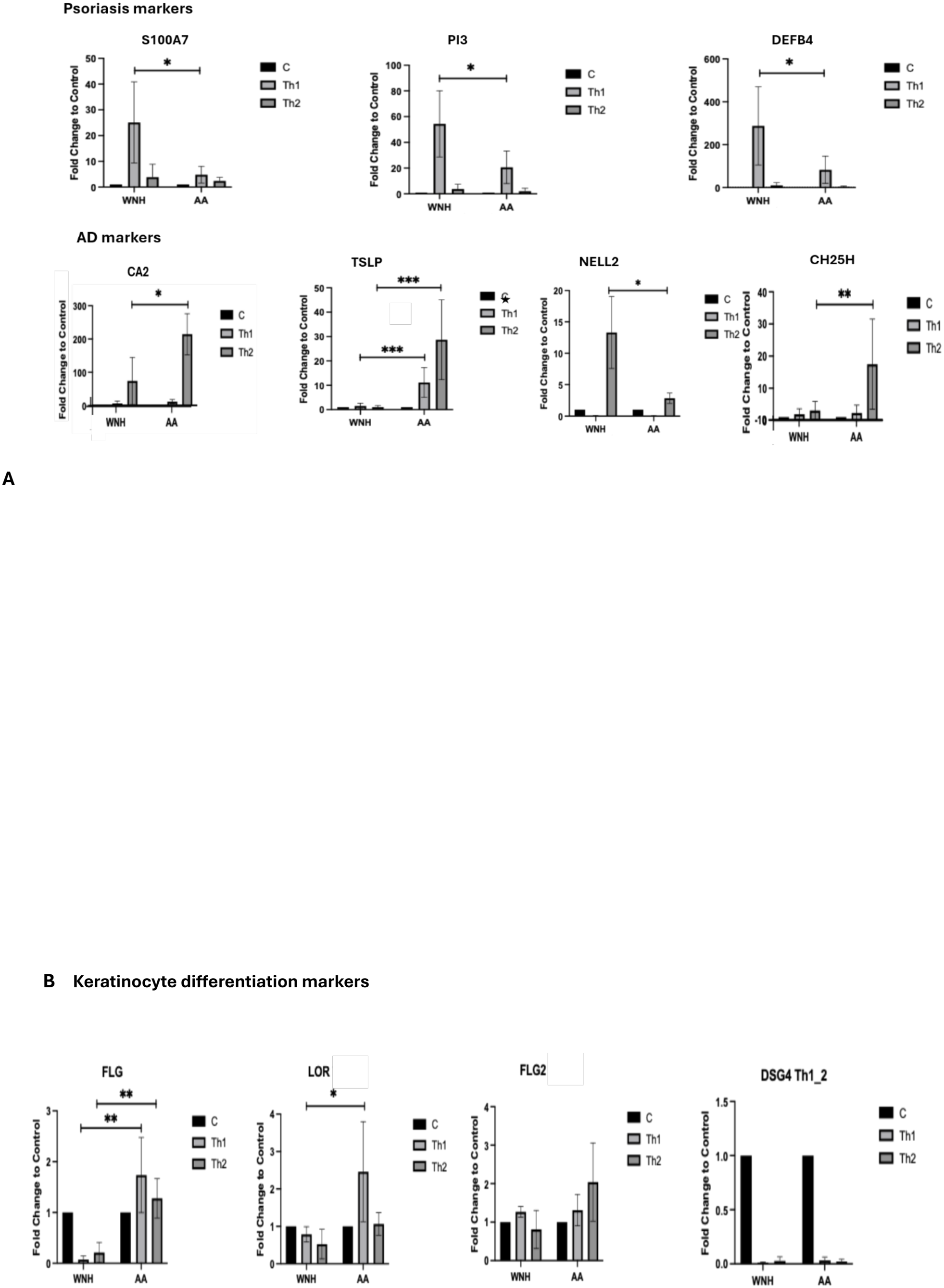
Validation of genes expression change in AA and WNH HSO after Th1 /Th2 treatment. **A.** RT-qPCR validation of psoriasis and atopic dermatitis markers induced by Th1 and Th2 cytokines in AA and WNH HSO. **B.** RT-qPCR validation of Th1 andTh2 cytokines effects on keratinocyte differentiation markers in AA and WNH HSO. RPL27 was used as a cDNA normalization control. Y axis is fold change of expression in treated versus endogenous control HSO. Statistical analysis was performed using an unpaired two-tailed Welch’s -test. Error bars represent mean ± SD. # Statistically significant difference ( < 0.05) in induction compared to endogenous control; * significant difference in induction of target genes in AA vs WNH groups.

Remarkably, cytokines also differentially affected epidermal differentiation/epidermal barrier genes. The expression of filaggrin and loricrin was markedly reduced in WNH organoids but was preserved or increased in AA organoids following all cytokine treatments (**Fig. 4B**).

### Distinct signaling responses accompany differential cytokine responsiveness

To determine whether the transcriptomic differences accompanied the differential activation of intracellular signaling pathways, we examined the status of activating phosphorylation of STAT1, STAT3, STAT6, NF-κB, and ERK1/2 following cytokine treatment.

Consistent with canonical IL-4/IL-13 signaling (Bao et al., 2013), Th2 cytokines induced STAT6 (Tyr641) phosphorylation in both AA and WNH organoids, although activation was consistently stronger in AA HSO (**Fig. 5A**). In addition, Th2 stimulation also selectively induced phosphorylation of STAT3 (Tyr705) and STAT1 (Tyr701) in AA organoids, whereas activation of these pathways was not detected in WNH HSO (**Fig. 5A**). Thus, Th2 cytokines activated a substantially broader JAK/STAT signaling network in AA epidermis than predicted by the classical STAT6 pathway alone. AA organoids also exhibited markedly stronger phosphorylation of NF-κB p65 (Ser536) following both Th1/Th17 and Th2 stimulation, whereas WNH organoids showed little or no NF-κB activation and even reduced p65 phosphorylation after Th2 treatment (**Fig. 5B**). Conversely, ERK1/2 activation compared to control levels was more pronounced in WNH HSO following Th1/Th17 stimulation (**Fig. 5B**).

**Figure 5.**
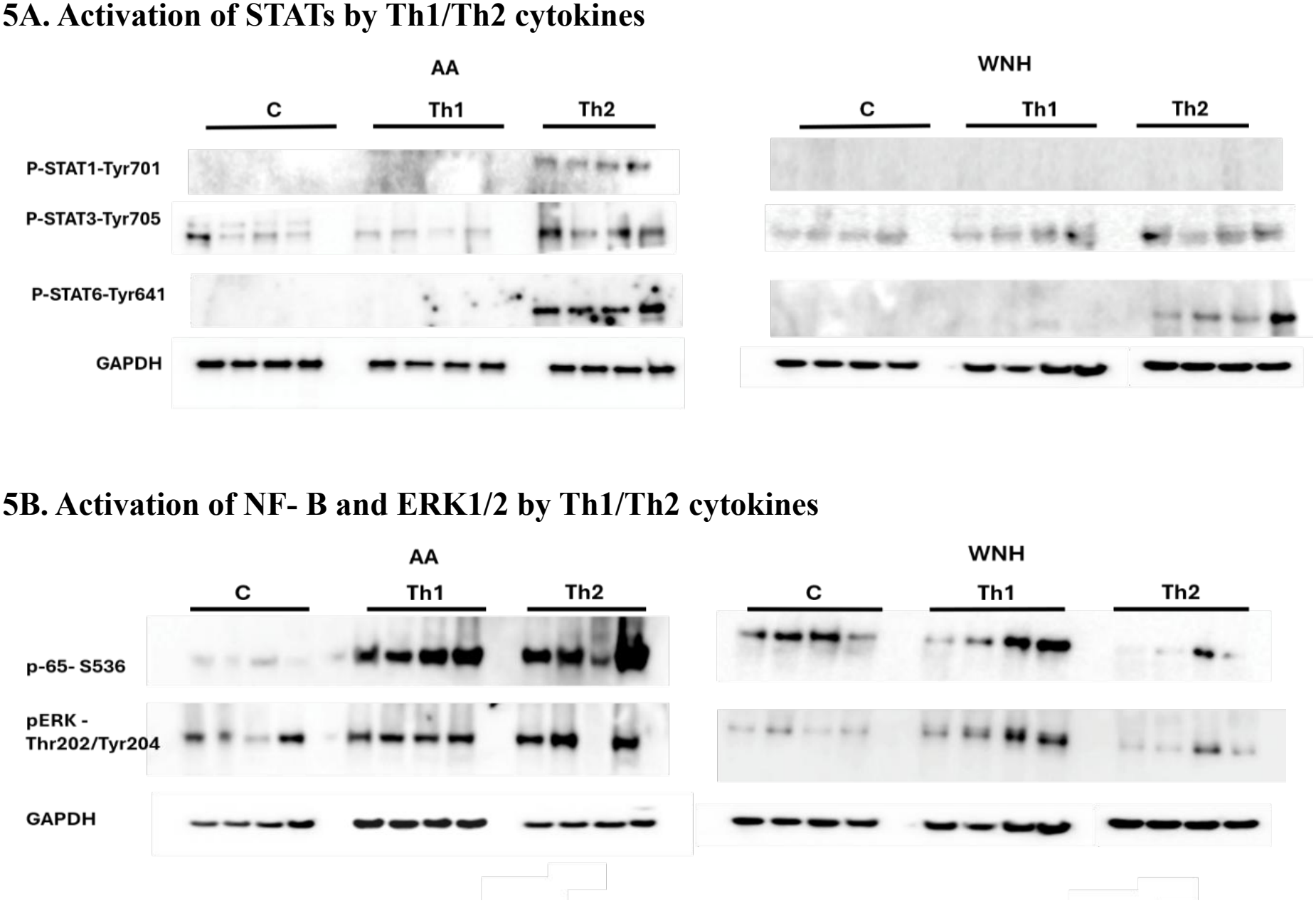
Activation of proinflammatory STAT, NF-B and ERK1/2 signaling pathways in AA and WNH HSO by Th1 and Th2 cytokines. HSO were treated with Th1 and Th2 cytokines for 72 h (as in Fig. 1). Protein extracts from epidermis were used for Western blotting. GAPDH was used as a loading control. Western Blots were quantified by normalizing protein bands to GAPDH. Statistical analysis of induction of respective proteins phosphorylation induced by Th1/Th2 vs endogenous control was performed by an unpaired two-tailed Welch’s -test. Error bars represent mean ± SD. * = < 0.05; ** = < 0.01; ** *= < 0.005; ns = not significant

Finally, we searched for putative NF-κB (RelA), MAPK-regulated AP1 (c-Fos and c-Jun separately) and STAT binding sites in DEG promoters using GTRD (Gene Transcription Regulation Database) - database that combines the results of ∼ 23,000 ChIP-Seq experiments performed in 30 cell types, not tissue/cell type specific (Kolmykov et al., 2021), and reports site count information for 65,000 transcribed DNA regions with ENSEMBL IDs representing coding and noncoding RNAs. For transcription factor (TF) binding sites, we selected meta-cluster analysis and a maximum gene distance of 5000 nucleotides to define transcription initiation sites in DEGs. To estimate the number of putative binding sites for the TFs RELA (P65), cFOS, cJUN, and STAT3 in DEG promoters after Th1 or Th2 treatment, we searched within (-100, 1000 bases) from the start codon. DEGs with ≥ 2 binding sites for specific TF were considered TF targets. We observed the increased number of DEGs potentially regulated by TFs under study (RELA, cFOS, cJUN, STAT1 and STAT3) in AA compared to WNH HSO only after Th2 cytokine treatment (**Fig. 6**). The scarcity of STAT6 binding sites identified in this specific database was too low for the analysis of STAT6-regulated DEGs.

**Figure 6.**
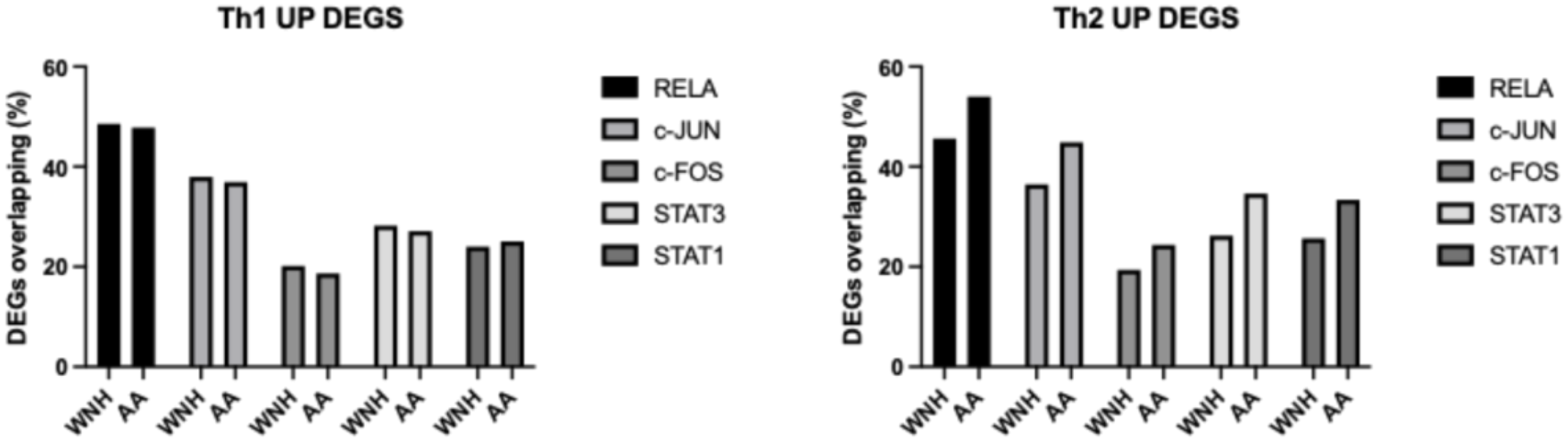
Analysis of NF-B, AP1 and STAT binding sites in DEG promoters using GTRD (Gene Transcription Regulation Database). Search was done for the putative binding sites within DEG promoters [-1000,+100 bp] for DEGs [GSE344511] as described in Materials and Methods.

## Discussion

Psoriasis and atopic dermatitis (AD) are traditionally considered the immune-mediated diseases driven by Th1/Th17 cytokines dominating in psoriasis and Th2 cytokines in AD (Czarnowicki et al., 2026; Kamata and Tada, 2023; Lowes et al., 2014; Weidinger and Novak, 2016). However, the increasing evidence indicates that keratinocytes are active regulators of skin inflammation rather than passive targets of immune responses. By producing cytokines, chemokines, antimicrobial peptides, and other inflammatory mediators, keratinocytes could initiate and amplify immune signaling in the skin (Kamata and Tada, 2023; Klimitz et al., 2025). Because most mechanistic studies have been focused on lesional skin, it has remained unclear whether population-specific molecular differences arise during chronic inflammation or reflect intrinsic properties of healthy skin/epidermis. Using HSO generated from neonatal AA and WNH keratinocytes, we demonstrate that normal epidermis exhibits distinct intrinsic cytokine response programs even before obvious morphological changes related to skin diseases become apparent.

One of our major findings is that AA and WNH keratinocytes display differential cytokine responsiveness. In a close parallel with the known differential population risk to AD and psoriasis, AA organoids mounted a markedly stronger transcriptional and signaling response to Th2 cytokines, whereas WNH organoids responded preferentially to Th1/Th17 stimulation. Although our skin organoid model does not recapitulate the complexity of keratinocyteimmune cell interactions *in vivo*, the data suggests that intrinsic epidermal properties may contribute to the earliest stages of disease-specific inflammatory programming.

The signaling studies provided further mechanistic support for the AA and WNH HSO transcriptomic differences. While IL-4/IL-13 activated STAT6 in WNH HSO, Th2 stimulation in AA keratinocytes additionally induced STAT1, STAT3, NF-κB and ERK1/2 suggesting the recruitment of a much broader inflammatory signaling network (**Figs 5 and 6**). It is known that the receptor system for IL-13/IL-4 differs between hematopoietic and non-hematopoietic peripheral cells. In lymphocytes and dendritic cells, IL-4 signals through the IL-4Rα/γC complex and activates only STAT6 transcription factor (Furue et al., 2020). However, the keratinocytes express IL-4Rα/IL-13Rα1 complex to which both IL-13 and IL-4 can bind and activate downstream JAK1/TYK2/JAK2 and then STAT6/STAT3 (Furue et al., 2020). In addition, in the epithelial cells expressing IL-4Rα/IL-13Rα1, IL4/IL13 cocktail could activate STAT1 (Wang et al., 2004). It was also reported that IL-4 and IL-13 may activate ERK and p38 MAPK pathways in human keratinocytes (David et al., 2001). Our results indicate that all mentioned above transcription factors were activated in AA but not in WNH keratinocytes in response to Th2 cytokines.

Conversely, Th1/Th17 cytokines preferentially activated ERK1/2 – an important marker of psoriatic skin lesions (Croft and Siegel, 2017; Lee et al., 2024) and a psoriasis-associated transcriptional program in WNH organoids. This phenomenon—where Th1/Th17 cytokines (typically TNF-α + IL-17) preferentially activate the ERK1/2 axis in WNH organoids while triggering NF-κB in AA organoids suggests ancestry-dependent pathway skewing, where WNH skin is molecularly wired to maximize Th1/Th17 (pro-psoriasis) signaling networks, whereas AA skin converts Th1/Th17 inputs into its dominant, default innate-immune NF-κB signaling.

Another important finding relates to the regulation of epidermal differentiation by Th1/Th2 cytokines. It is well known that both Th1 and especially Th2 cytokines inhibit expression of filaggrin, loricrin and other differentiation markers in keratinocytes (Eyerich et al., 2019; Peters et al., 2026; Scheurer et al., 2024; Todorovic et al., 2022). Here we observed that filaggrin and loricrin expression was significantly reduced only in WNH organoids. This finding is consistent with clinical studies showing that filaggrin deficiency and filaggrin loss-of-function mutations are not prevalent in African American patients with AD (Brunner and Guttman-Yassky, 2019; Margolis et al., 2018) and suggests that epidermal differentiation and inflammatory signaling can be regulated independently.

Several limitations of our study should be acknowledged. The skin organoids were generated from neonatal keratinocytes and thus lack resident immune cells, vascular components, and other features of adult skin that contribute to inflammatory disease. In addition, although transcriptomic and biochemical analyses consistently demonstrated population-specific cytokine responses, the molecular mechanisms responsible for these differences including the role of IL1R1/Myddosome axis activation requires further investigation.

In summary, our results suggest that intrinsic signaling landscape bias AA and WNH epidermis toward distinct cytokine response programs, thereby contributing to the divergent inflammatory trajectories associated with AD and psoriasis. These findings also identified the epidermis itself as an active determinant of early inflammatory programming rather than only a downstream responder to immune-derived cytokines.

## Abbreviations

AA: African American
AD: atopic dermatitis
DEG: differentially expressed gene
FC: fold change
GSEA: gene set enrichment analysis
HSO: 3D human skin organoid
IL: Interleukin
NHEK: normal human epidermal keratinocytes
qRT-PCR: quantitative real-time polymerase chain reaction
SPRR: small prolinerich proteins
TF: transcription factor
TNFα: tumor necrosis factor alpha
WNH: White Non-Hispanic

## Acknowledgments

We acknowledge Northwestern University Genomics Facility/Sequencing Core (for RNA-sequencing and data presentation) and SBDRC (<u>P30AR075049</u>) STEM Core for technical support in experiments with HSO. This work was supported by 5R21AR081520 and 5R21AI168798 (to IB), UC2AR081033, R01AR080662 and <u>P30AR075049</u> (to LCT) and by LEO Foundation LF-OC-26-002861 (To LCT, IB).

## Data Availability Statement

All raw and preprocessed RNASeq data used in this study are deposited in the GEO database with the GEO accession number GSE344511 (the data will become publicly available on January 03, 2027). All other data generated or analyzed during this study are included in this article.

## Ethics Statement, including approving institution name

Human skin organoids made from neonatal keratinocytes were provided by Northwestern Skin Biology and Diseases Resource-Based Center (SBDRC). All studies were approved by the Northwestern University Institutional Review Board (IRB protocol # STU00009443). Neonatal foreskin tissue was approved for collection under STU00009443 with a waiver of consent.

## Author Contributions

Conceptualization, I.B.; methodology, D.T., P.G., B.P.W. and I.B.; software, D.T.; validation, P.G., formal analysis, D.T., P.G., B.P.W. and I.B.; investigation, D.T., and P.G.; resources, I.B. and B.P.W.; bioinformatics analysis, D.T., L.C.T; data analysis D.T. and I.B.; writing/manuscript preparation, I.B. and P.G.; visualization, P.G., B.P.W., and I.B.; project administration, I.B.; funding acquisition, I.B. All authors have read and agreed to the published version of the manuscript.

